# Detectability and effect of rhodamine B on *Anopheles gambiae* mating competitiveness assays

**DOI:** 10.64898/2026.12.15.774434

**Authors:** Katelyn Cavender, Ilsse Ortega Eguia, Keri Oxendine Harp, Ellen M. Dotson, Priscila Bascuñán

## Abstract

Insect marking is a valuable tool for studying insect behavior and physiology. Rhodamine B (RhB), a magenta-colored fluorescent dye, can mark males internally and externally when administered orally and can be used to assess mating events. RhB has been used to track male mating success in mark-release-recapture studies of *Aedes aegypti;* however, its use in *Anopheles* mosquitoes remains understudied. We evaluated RhB in mating-competitiveness assays in which marked and unmarked *Anopheles gambiae* (G3) males were exposed to unmated females over three nights. We first assessed whether cage size and sex ratio affected the mating competitiveness of 0.2% RhB-marked males. We then compared males marked with 0.1% or 0.2% RhB in direct competition with unmarked males. Male survival was monitored under two of the conditions. Cage size and sex ratio did not significantly affect the mating success of males marked with 0.2% RhB. However, when marked and unmarked males competed directly, females consistently mated more frequently with unmarked males. At 0.2% RhB, females mated with marked males at a frequency significantly below the 50% expected under random mating (37.76%; P = 0.0197). In contrast, the mating frequency of males marked with 0.1% RhB did not differ from 50% (44.90%; P = 0.3634). Although the pattern was consistent across experiments, the difference in mating success between the two RhB concentrations was not statistically significant (P = 0.3842). RhB marking did not affect male survival during the mating period. RhB provides a practical method for marking *An. gambiae* males and assessing mating events without detectable effects on survival. However, 0.2% RhB may impose a competitive disadvantage that becomes apparent only in direct mating competition. These findings suggest a dose-dependent effect of the marker that should be further investigated and highlight the importance of validating markers in the species of interest.

## Introduction

Insect marking is a technique that has been widely used to understand the dynamics of insect populations [1]. Marking has been particularly useful for Mark-Release-Recapture (MRR) field studies of mosquito vectors of infectious diseases, such as those that transmit the malaria parasite or dengue virus. By marking mosquitoes and then releasing them back into the wild, researchers can estimate bionomic parameters of field populations that are essential for assessing vector control tools, such as population size, adult dispersal, and male participation in swarms, among others.

Most mosquito marking methods include external markers, such as dusts and dyes, which are generally fast, inexpensive, and simple to apply (e.g., Culbert et al. 2020). However, they can present some disadvantages. Dust or powders, for instance, can be transferred from marked to unmarked mosquitoes, and, depending on the mosquito species, they can increase their mortality [2, 3]. Other methods include stable isotopes, such as carbon-13 (¹³C) and nitrogen-15 (¹⁵N). These are durable markers that can be applied during larval development and used to track adult mosquitoes and assess mating success [4, 5]. They have been useful in field and semi-field studies of *Anopheles*, *Aedes*, and *Culex* populations [6, 7]. However, isotope marking may impose fitness costs in *Anopheles* mosquitoes [4, 8] and generally requires specialized, relatively expensive detection methods such as mass spectrometry [4, 7]. Alternative markers include fluorescent chemical agents able to label mosquitoes both internally and externally, such as uranine and rhodamine B (RhB) [9, 10]. RhB is a magenta-colored fluorescent dye that can remain detectable for at least three weeks when provided to adults as part of their sugar or honey meals [9, 10]. Depending on the concentration, RhB can be visible to the naked eye, making marked mosquitoes easily traceable, as these appear pink internally and externally [9, 10]. RhB has been detected in the reproductive tissues of both *Anopheles* and *Aedes* mosquitoes after a single oral exposure [9, 10]. In males, the dye can also label seminal fluids and be later detected inside the female spermathecae (i.e., the female’s sperm storage organs) for several days after mating [9, 10]. Importantly, no significant impact has been reported on *Anopheles* male survival for at least three weeks after exposure to ≤0.2% RhB [9]. RhB has been used to assess male mating competitiveness in *Ae. aegypti* under laboratory, semi-field, and field conditions [10, 11]. Similarly, RhB-marked *Ae. aegypti* males were used in an MRR study to assess the movement, survival, and mating interactions of marked mosquitoes for a future large-scale Incompatible Insect Technique (IIT) release program in Australia [12]. In *Anopheles*, its used has not yet been fully explored. One study applied RhB topically to *An. saperoi* to estimate flight range and spatial distribution following field release [13]. To date, only one study has evaluated orally administered RhB for assessing male mating events and competitiveness in *Anopheles* mosquitoes, reporting no apparent adverse effects under laboratory conditions [9]. Here, we further evaluate the suitability of RhB for assessing mating competitiveness in *An. gambiae* (G3) mosquitoes by examining the mating competitiveness of marked males under various conditions, including cage sizes and male-to-female ratios during mating, as well as RhB concentration during the marking period.

## Methods

### Mosquito rearing and general workflow

*An. gambiae* (G3 strain, hybrid) mosquitoes (MR4 number MRA-112, BEI Resources, Manassas, VA) were reared under standard conditions (12:12 light: dark cycle with sunrise and sunset, 27.2 ± 0.2°C, and 83.1 ± 3.0% relative humidity). Larvae were fed with Doctors Foster and Smith Staple Koi food. Males were separated from females as pupae under a stereomicroscope (Olympus SZX7) and placed in separate cages according to sex to ensure that no mating occurred before crossing. The experiments consisted of three main steps (Fig 1): *1. Individual cages and male marking*: for each replicate, a cage of females and a separate cage of males were fed a 10% sucrose (weight/volume) solution in water (sugar water). A second cage of males was fed 10% sugar water with RhB (Sigma-Aldrich, Whitby, Canada) at 0.2% (w/v), as recommended by Aviles et al. (2020, direct communication). For the concentration test, a cage of males was also fed 10% sugar water with 0.1% RhB, as previously used by other authors [9]. After three nights, 10-20 RhB-fed males were examined for fluorescent marking under a fluorescence microscope (Olympus SZX7 microscope with X-Cite Series 120 Q light source) using an RFP filter (Ex: 545-580, EM: 610) to confirm that all RhB-exposed males were marked (i.e., fluorescent), *2. Crosses set up and mating:* crosses were set up in either a small (24.5 x 24.5 x 24.5 cm, ∼15 L) or a large (47.5 x 47.5 x 47.5 cm, ∼100 L) cage (Bugdorm®, Taichung, Taiwan) with specific sex ratios (discussed below). Mosquitoes were allowed to mate for three nights. During this period, male and female mosquitoes were fed on 10% sugar water*. 3. Mating/marking status assessment:* Spermathecae were dissected and analyzed as described below in the respective sections.

**Figure 1.**
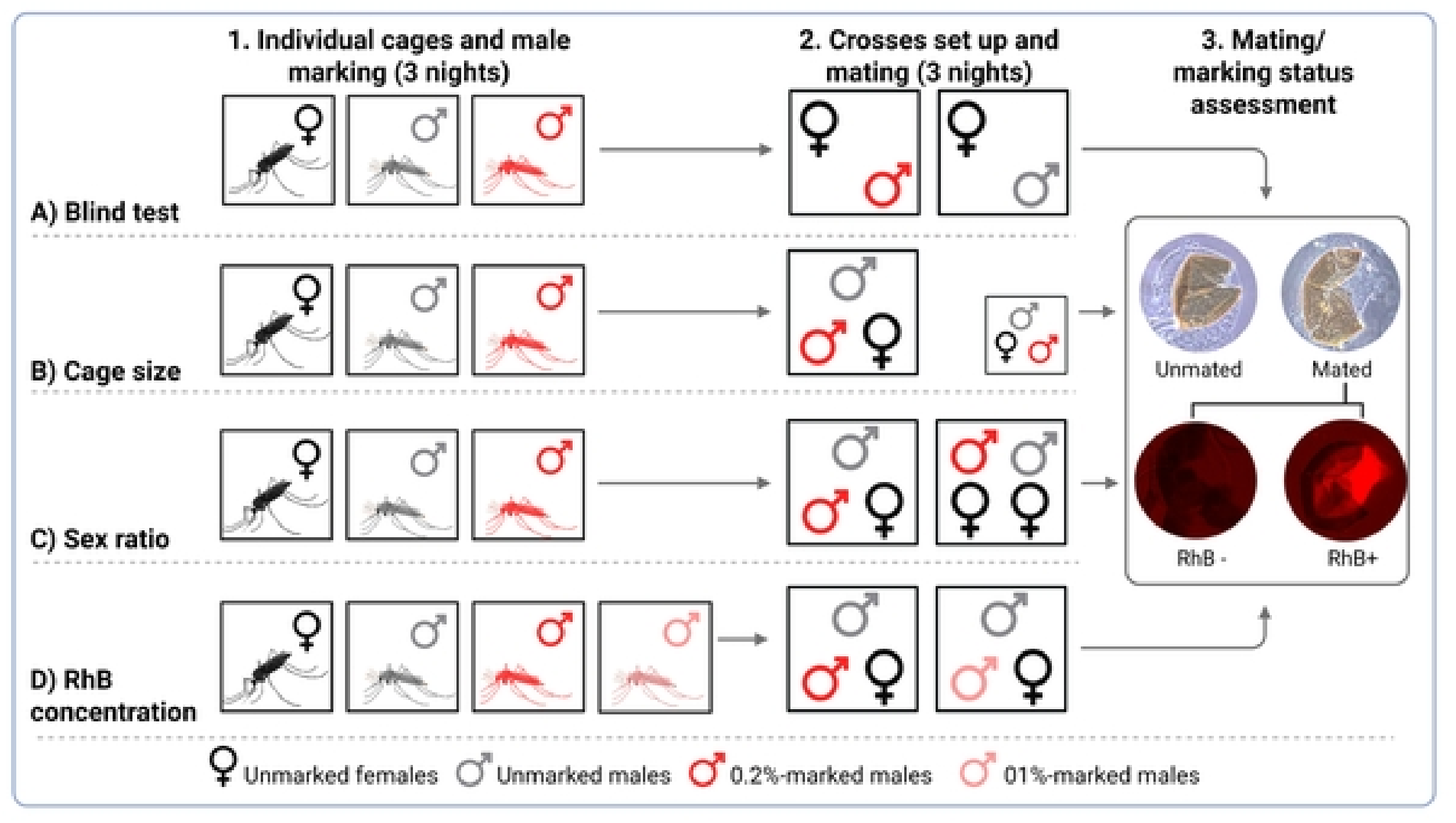
Schematic representation of the experimental design. Diagram showing the methodology used during a preliminary blind test and the experiments to assess the effect of cage size during mating, sex ratio during mating, and rhodamine B (RhB) concentration during the male marking period.

### Preliminary detection test

An initial blind experiment was conducted to estimate the accuracy of detecting RhB in the female spermathecae. Prior to setting up the crosses, 10-20 RhB-fed unmated males were examined after three nights of marking to confirm their fluorescence status externally and internally (testis and male accessory glands, MAGs). This was done using brightfield illumination and an RFP filter (Ex: 545-580, EM: 610) with an Olympus SZX7 microscope and an X-Cite Series 120 Q light source. Subsequently, two crosses were set up in small cages; one cage contained unmarked females and males, and the other cage contained unmarked females and 0.2% RhB-marked males (Fig 1A). After three nights, females from each cage were collected, and their spermathecae were dissected in PBS and mounted on slides (details in ‘*Mating and marking status of female spermathecae’*). Approximately 15 females were aspirated from each cage for dissections. Dissections and observations of spermathecae were performed as a blind experiment, in which a laboratory technician assigned a letter to each group and randomly presented individual spermathecae from both groups to two observers using the screen of an inverted microscope (EVOS® fl, AMF-4305). The observers, who were blinded to the treatment, simultaneously recorded the mating and marking status for each spermatheca presented. The unblinded laboratorian then matched the observers’ assessments to the known cage of origin to determine the accuracy of the assessments based on the expected RhB-marking status of each mated female.

### Mating competitiveness assays

We analyzed the potential effect of RhB on the mating competitiveness of marked males under three conditions: 1) cage size during mating, 2) sex ratio during mating, and 3) RhB concentration during the male marking period. To determine the effect on male mating success as a function of cage size during mating, crosses were set up with 50 unmarked males, 50 0.2% RhB-marked males, and 50 unmarked females in either a small or a large cage (Fig 1B). Next, to assess the effect of sex ratio during mating, crosses were set up in two large cages, containing 50 unmarked males, 50 0.2% RhB-marked males, and either 50 unmarked females (1:1:1 ratio) or 100 unmarked females (1:1:2 ratio) (Fig 1C). Finally, to understand the potential effect of RhB concentration, two crosses were set up in large cages containing 50 unmarked females, 50 unmarked males, and either 50 0.1% RhB-marked males or 50 0.2% RhB-marked males (Fig 1D). For all experiments, unmated females were simultaneously exposed to both marked and unmarked unmated males and allowed to mate for three nights. The mating and marking status of each female spermatheca was then analyzed (Fig 1). During the three-night mating period, male and female survival was monitored for the last two conditions (sex ratio and RhB concentration). Dead males were observed under a fluorescence microscope to determine their marking status. Three biological replicates were performed for each condition.

### Mating and marking status of female spermathecae

After three nights of mating, females were collected from their respective experimental cages and anesthetized on ice. To assess the presence of sperm, individual spermathecae were dissected in a drop of 1X PBS on a glass slide and carefully transferred, with a minimal amount of tissue debris, into a 5 mm well microscope slide containing mounting medium with DAPI (VectaShield Antifade Mounting Media with DAPI, Vector Laboratories). Coverslips were placed, and slight pressure was applied over them with the back of the forceps to break open the spermatheca and allow for easy visualization of the sperm. Spermathecae were then observed using an inverted microscope (EVOS® fl, AMF-4305). The presence of sperm was determined using a DAPI filter (Ex: 357, Em: 447 nm) while an RFP filter (Ex: 531, EM: 593) was used for detecting RhB. If the insemination status was dubious, it was confirmed using brightfield at 40X phase 2 contrast and DAPI filters on a compound microscope (Olympus BX43 with a CoolLED pE-300^lite^). Mating rates were calculated by dividing the number of females with sperm in their spermatheca by the total number of females analyzed. Marking rates were calculated as the number of spermathecae positive for RhB over the total number of mated females. If the mating and/or marking status assessment of the two observers did not match, the status of the sample was determined by a third observer. If at least two observers were not certain of the status, samples were identified as ‘uncertain’.

### Statistical analysis

The effects of cage size, sex ratio, and male concentration on mating success were evaluated in separate experiments. Within each experiment, the mating success of marked and unmarked males was compared using Fisher’s exact tests. Additionally, two-tailed binomial tests were conducted to compare observed versus expected mating rates for each male type and condition. Overall mating rates and female and male mortality rates were assessed using Fisher’s exact tests. All statistical tests were performed at a significance level of 0.05 using GraphPad Prism version 11.0.2 for Windows (GraphPad Software, San Diego, California, USA, www.graphpad.com).

## Results

### Preliminary detection tests

Our preliminary tests confirmed that after three nights of oral exposure to 0.2% RhB, in all male mosquitoes sampled the marker was easily visualized both externally and internally, including their reproductive tracts (testes and MAGs) (Fig 2A), as had been previously reported [9]. The marker was easily observed by the naked eye (pink color), as well as under brightfield and fluorescence microscopy using an RFP filter.

**Figure 2.**
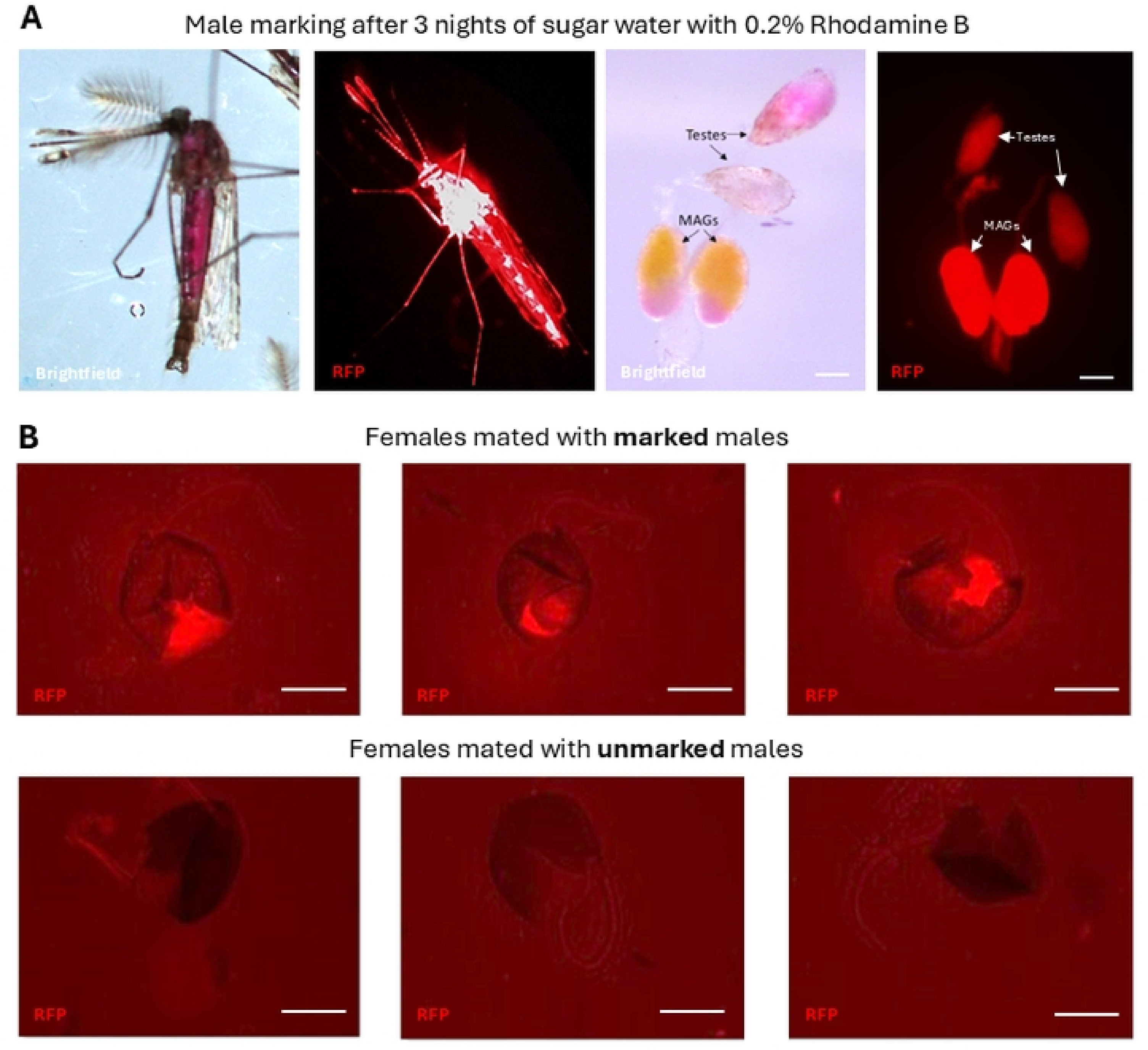
Rhodamine B marking efficiency. A) Microscopy images of male adults and their reproductive tract after three nights of exposure to sugar water with 0.2% RhB. B) Examples of spermathecae from females that mated (sperm positive) with either 0.2% - marked males (top panels) or unmarked males (bottom panels) during a preliminary blind test. MAGs: male accessory glands. Bars represent 100 µm.

We then sought to assess the efficiency with which an observer can detect the marker once the seminal fluids are transferred into the female spermathecae during mating. For this, the mating and fluorescence status of the spermathecae of females that were exposed for three nights to either 0.2% RhB-marked males or unmarked males was assessed by two observers in a blind test. Results showed equal mating rates of 92.8% (13/14) for both groups. Additionally, all (13/13) of the females that mated with marked males (sperm positive) contained red fluorescent sperm, which was more easily detectable around the opening area of the spermatheca (e.g., Fig 2B, top panels). These were distinguished by both observers without ambiguity. Consistently, no fluorescence was detected in most (12/13) females that mated (sperm positive) with unmarked males (e.g., Fig 2B, bottom panels). One spermatheca from this group presented autofluorescence; however, when looking more closely, the location of the fluorescence did not overlap with that of the sperm. The sample was identified as ‘uncertain’ by both observers.

### Mating and mortality rates during mating competitiveness assays

No significant differences were observed in mating rates across any experimental condition compared with their respective comparator groups (Fisher’s exact test, P > 0.05; percentages and P values are provided in S1 Fig).

For the experiments in which mortality was monitored during the mating period (sex ratio and RhB concentration), female mortality did not differ significantly between experimental groups (sex ratio: 1:1:1 vs. 1:1:2, Fisher’s exact test, P = 0.7560; RhB concentration: 0.1% vs. 0.2%, Fisher’s exact test, P > 0.9999; S1 Table). Male mortality was affected in the sex ratio experiment but not the RhB concentration experiment (S1 Table). In the sex ratio experiment, unmarked males showed higher mortality than marked males in both cage setups, with mortality rates of 13.3% (20/150) and 25.3% (38/150) for unmarked males compared with 5.3% (8/150) and 6.0% (9/150) for marked males in the 1:1:1 and 1:1:2 conditions, respectively (Fisher’s exact test, P = 0.0275 and P < 0.0001; S1 Table). Consistently, overall male mortality was significantly higher in the 1:1:2 condition compared with the 1:1:1 condition (15.6% vs. 9.3%, respectively; Fisher’s exact test, P = 0.0258). In contrast, no significant differences in male mortality were detected between RhB concentrations (10.0% vs. 7.7% mortality for 0.1% and 0.2% RhB, respectively; Fisher’s exact test, P = 0.3638), nor between marked and unmarked males within either RhB treatment (P > 0.9999; S1 Table).

### Mating competitiveness assays

When assessing the potential effect of RhB marking on male mating competitiveness across conditions, we found no significant differences in mating success between any experimental cages and their respective comparator groups (Fisher’s exact tests, detailed results in Table 1). However, when evaluating whether the observed mating frequencies deviated from an expected 50% probability of random mating with either a marked or an unmarked male, we found that females mated significantly more often with unmarked than with RhB-marked males (Two-tailed binomial test, detailed results in Table 1). This deviation was consistent in the cage size and sex ratio experiments, both of which included males marked with a 0.2% RhB sugar solution.

**Table 1.** Comparison of expected versus observed females with RhB in their spermathecae for each condition.

| **Condition** | **Cage size** | **Sex ratio** | **% RhB** | **Expected (E)<br>RhB+ females** | **Observed (O)<br>RhB+ females** | **E vs O<br>(Two-tailed binomial test)<br>P value** | **Pairwise comparison<br>(Fisher’s exact test)<br>P value** |
|---|---|---|---|---|---|---|---|
| Cage size | Small | 1:1:1 | 0.2 | 50% | **33.94%**<br>(37/109) | **0.001** | 0.7742 |
|  | Large | 1:1:1 | 0.2 | 50% | **32.08%**<br>(34/106) | **0.0003** |  |
| Sex ratio | Large | 1:1:1 | 0.2 | 50% | **34.62%**<br>(27/78) | **0.0066** | >0.9999 |
|  | Large | 1:1:2 | 0.2 | 50% | **38.82%**<br>(66/170) | **0.0044** |  |
| % RhB | Large | 1:1:1 | 0.1 | 50% | **44.90%**<br>(44/98) | 0.3634 | 0.3842 |
|  | Large | 1:1:1 | 0.2 | 50% | **37.76%**<br>(37/98) | **0.0197** |  |

RhB: rhodamine B; E: Expected percentage of females with rhodamine B in their spermathecae (RhB+) assuming random mating. O: Observed percentage of RhB+ females. Experiments in which the observed mating frequency differed significantly from the expected mating frequency are presented in bold. Only mated females are included in this table.

To further examine whether RhB concentration contributed to this deviation in mating preference, we compared mating success between unmarked males and males marked with either 0.1% or 0.2% RhB. Results showed that females mated with 0.2% RhB-marked males at a frequency of 37.76%, significantly lower than the 50% expected by random mating (binomial test, P < 0.05), and consistent with the values observed in the cage size and sex ratio experiments. In contrast, 44.9% of females mated with 0.1% RhB-marked males, a proportion that did not differ significantly when compared to an expected 50% under random mating (binomial test, P > 0.5). No significant difference was observed when conducting a pairwise comparison between 0.1% and 0.2% RhB.

## Discussion

In this study, we evaluated the use of RhB as a seminal marker for assessing *An. gambiae* (G3) male mating success under three experimental settings. A preliminary test confirmed that oral exposure of male mosquitoes to 0.2% RhB for three nights provided consistent and robust marking of external tissues and reproductive organs, including the testes and MAGs. These results align with previous reports showing that orally administered RhB is a practical and cost-effective tool for marking *Anopheles* and *Aedes* male mosquitoes internally and externally [9, 10]. Moreover, the preliminary blind test, where observers did not know the group the spermathecae came from (cage with marked or unmarked males), showed that the marker is reliably detectable in the spermathecae of females that mate with marked mosquitoes. However, the test also revealed that a small percentage (7.7%) of spermathecae from females that mated with unmarked males may exhibit autofluorescence. Previous observations conducted in our laboratory have indicated that such samples can result from low-quality dissections or improper slide mounting, leading to autofluorescence caused by tissue debris, air bubbles, or other artifacts (e.g., S2 Fig, bottom panels). Thus, in the absence of high-quality dissections and an experienced observer, a negative sample can be easily misidentified as a ‘false positive’ and therefore bias the overall outcome. These preliminary observations were taken into consideration for our mating competitiveness assays, in which all dissections and slide preparations were carefully performed to minimize potential ’false positive’ or ’uncertain’ samples.

When testing the suitability of using RhB for mating competitiveness assays, we found that neither cage size nor sex ratio significantly affected the ability of either of the two male types to mate, under the conditions tested. This means that similar percentages of RhB-positive spermathecae were observed between comparator groups, regardless of experimental condition. However, both assays revealed that RhB-marked male mosquitoes were significantly less competitive than those not exposed to the marker, a trend consistent across conditions (sex ratio and cage size). Both tests were conducted using males exposed to 0.2% RhB, a concentration that was selected based on previous studies demonstrating its effectiveness for marking *Anopheles* [9] and *Aedes* [10, 11] mosquitoes without adversely affecting their survival or mating success. Although the literature recommends using concentrations of RhB of 0.2%, or even 0.4%, for mating tests in *Aedes* mosquitoes [10–12], our findings showed that 0.2% RhB-marked *Anopheles* mosquitoes were not able to reach the 50% expected mating rate in any of our mating competitiveness assays. Males that were marked with 0.2% RhB across the different conditions only accounted for 35.4% (± 2.8 SD) of the matings, showing that these were consistently outcompeted by unmarked males. A slight increase in mating success was observed when males were marked with 0.1% RhB, showing a mating rate of 44.9%, a percentage statistically similar to the expected equal mating probability of 50%. Although the increase was not large enough to result in a statistically significant difference in mating success between the 0.1% and 0.2% marked groups (as determined by Fisher’s exact test), results suggest a potential dose-dependent effect of RhB on male mating success that warrants further investigation. Aviles et al. (2020) reported no detectable effect of RhB on *Anopheles* male mating competitiveness at either 0.1% or 0.2% RhB. Several factors may explain the differences between the two findings. First, based on our preliminary testing, it is plausible that false positive samples were accidentally included, biasing the results. Differences in experimental design may also have contributed to the contrasting findings. Aviles et al. (2020) allowed mosquitoes to mate for 4–7 nights, compared with 3 nights in our study, and used lower mosquito densities per cage (20 marked males, 20 unmarked males, and 40 females) than those used in our experimental cages (50 marked males, 50 unmarked males, and either 50 or 100 females). In nature, male mating competition is driven by the ability of males to locate and mate with a female faster than another, rather than through direct male-male confrontation [14]. Therefore, the combination of lower density and longer mating period used by Aviles et al. (2020) may have provided RhB-marked males more opportunities to mate with unmated females, potentially reducing the likelihood of detecting an effect of RhB on mating competitiveness.

Similar to Aviles et al. (2020), we observed no increase in mortality among RhB-marked males during the mating period, suggesting that reduced survival is unlikely to explain their lower mating success. In fact, in the sex-ratio condition, RhB-marked males experienced lower mortality than unmarked males but were nevertheless outcompeted in mating success. Together, these findings suggest that the observed reduction in mating success of RhB-marked males was not attributable to differences in male survival during the mating period. Instead, results may suggest a dose-dependent effect of RhB-marking on male mating competitiveness, which was slightly more pronounced at the higher dose.

Our preliminary blind assay showed that when only RhB-marked males were present in the cage, more than 90% of females were mated, a rate comparable to that observed when only unmarked males were present. Although the number of mosquitoes and cage size differed from those in the mating competitiveness assays, these findings indicate that 0.2% RhB-marked males are physiologically capable of displaying courtship and successfully inseminating females and, instead, may suggest that when unmarked males are also present in the same cage of 0.2%-marked males, females prefer to mate with unmarked males. This pattern, consistently observed throughout experiments, suggests that 0.2%-RhB marking does not prevent males from mating but seems to affect one or more components of pre-copulatory performance, an effect that becomes apparent only when marked males compete directly with unmarked males. Evidence has shown that females may interact with multiple males before mating [15], suggesting that mating success depends on a series of pre-copulatory interactions that could result in insemination or in female rejection, as observed in other mosquito species [16]. Moreover, there is evidence of assortative mating in *Anopheles* and *Aedes* mosquitoes, where females show a preference to mate with partners sharing similar characteristics. For instance, in *Aedes* mosquitoes, smaller females prefer to mate with smaller males [17]. In *An. gambiae* s.s., assortative mating between insectary-reared and wild mosquitoes has also been observed, suggesting that genetic, as well as environmental factors, can influence mating success [18]. In this context, RhB marking at 0.2% may alter the visual appearance of males, making them distinguishable from unmarked males and potentially less attractive to females. However, to better understand how RhB interferes with the ability of marked males to achieve a successful mating event in the presence of unmarked males, other factors should be explored, such as the proportion of mating attempts made by each male type, differences in male size, and any potential changes in their ability to fly or synchronize the female wing beat in the presence of unmarked competitors. For instance, previous work has demonstrated that mosquito flight activity, which is essential for mating success, can be influenced by physiological and environmental factors, including nutritional status [19].

The observed deviation from an expected mating probability of 50% when 0.2% RhB-marked males compete for mating raises important considerations for any studies that plan to use this marker to estimate male mating competitiveness, particularly those relying on *Anopheles* male releases for vector control. Even small reductions in competitiveness could bias the estimates of the strains’ performance in the field if these are not considered. As indicated by Hagler and Jackson (2001) in their comprehensive review, a marker that is ideal for one insect species may not be suitable for another species; thus, the most suitable marker and concentration should be determined by preliminary testing of each species.

Overall, this study showed that 1) RhB transfers efficiently during mating, with easy detection of the dye in the female spermatheca; however, the assessment can lead to false positive samples if dissections are not done properly and observers are not experienced in distinguishing autofluorescence, 2) RhB-marked males survive equally, or more than unmarked males, 3) RhB-marked-males can mate with high success in the absence of unmarked males, however, 4) 0.2%-RhB-marked males are outcompeted in the presence of unmarked males, which is less pronounced in 0.1%-RhB-marked mosquitoes, suggesting a dose-dependent effect of the marker that should be further investigated and 5) cage size and sex ratio do not affect male mating competitiveness outcomes under the conditions tested in this study.

## Acknowledgements

*Anopheles gambiae* G3, MRA-700 strain was obtained through BEI Resources, NIAID, NIH: MRA-112. We thank Mark Q. Benedict and John Gimnig for reviewing and commenting on the draft manuscript.

## Supporting information

**S1 Figure.** Mating rates were consistent throughout experiments, with similar percentages of females with sperm in their spermathecae for each of the conditions tested: cage size, male: female ratio during mating, and rhodamine B (RhB) concentration during the marking period. Fisher’s exact tests for all comparisons.

**S2 Figure.** Examples of spermathecae of females mated with unmarked males. The top panels showed no fluorescence, as expected, while the bottom panels showed autofluorescence due to incorrect mounting or tissue debris.

